# Deoxyhexose assay measures fucoidan for macroalgae carbon evaluation

**DOI:** 10.64898/2026.12.07.771895

**Authors:** Leonard Rößler, Jan-Hendrik Hehemann

## Abstract

Brown algae and diatoms exude substantial quantities of fucoidan, a polysaccharide composed primarily of the deoxyhexose L-fucose. Fucoidan shows potential as a marine carbon sink for climate mitigation, for example, via aquafarming. However, quantifying fucoidan-derived fucose requires time- and resource-intensive high-performance liquid chromatography or mass spectrometry. Here, we evaluate and improve a broadly applicable spectroscopic assay to measure fucoidan after a gentle one-step chromatographic extraction from seawater. The assay reliably measures fucoidan in the presence of other sugars, proteins, and high salt concentrations. Furthermore, the assay is highly sensitive, with a limit of detection of 0.21 µg mL^−1^, and has a linear dynamic range up to 200 µg mL^−1^. Thus, we propose that combining simplified anion exchange chromatography with the deoxyhexose assay offers a standardized and cost-effective option for measuring fucoidan and assessing the carbon sequestration potential of natural brown algae populations and aquafarms.

## 1 Introduction

Blue carbon strategies aim to manage marine ecosystems to either increase the capture or prevent the release of greenhouse gas carbon (Calvin et al. 2023). Data-driven policy advisors highlight that climate action demands both rapid reductions in greenhouse gas (GHG) emissions and the expansion of negative emissions (IEA 2021; Calvin et al. 2023; Dighe 2024; Yang et al. 2026). Here, we define negative GHG emissions as pathways that remove GHGs, namely carbon dioxide, from the atmosphere. Negative emissions are crucial to counteract the release of new GHGs, slow down current atmospheric warming, and support cutting net emissions. Measures to capture GHGs from the atmosphere are diverse and range from afforestation to soil carbon sequestration and carbon dioxide removal approaches (Calvin et al. 2023). However, in comparison to terrestrial carbon capture strategies, marine strategies are less recognized because of larger uncertainty and fewer studies on their quantitative contribution to carbon dioxide removal and ecological consequences of large-scale macroalgae cultivation (European Environment Agency 2022; Ricart et al. 2022; Chopin et al. 2024). Despite these uncertainties, the potential of marine environments as blue carbon ecosystems is estimated to be large (Duarte et al. 2005; Krause-Jensen and Duarte 2016; Froehlich et al. 2019; Macreadie et al. 2019; Calvin et al. 2023; Wang et al. 2023).

Brown algae are promising contributors to enhancing GHG capture in blue carbon strategies (Zhang et al. 2023; Feng et al. 2026). Brown algae farming, in particular, offers a scalable option for increasing blue carbon production, given few spatial constraints, flexible placement in coastal waters due to its floating nature, cultivability on artificial substrates, and efficient algae-derived carbon burial beneath algae farms (Froehlich et al. 2019; DeAngelo et al. 2023; Duarte et al. 2025). These are important advantages over blue carbon production by seagrass cultivation that relies on sea level and suitable sediments for growth (Saunders et al. 2013; Capistrant-Fossa and Dunton 2024). Moreover, brown algae are highly productive carbon dioxide fixers and convert about 2.9 Pg carbon annually into organic matter through photosynthesis. Thereby, brown algal production surpasses the sum of net primary productivity of seagrass, salt marshes and mangroves (Duarte 2017). A large fraction of the fixed carbon is incorporated into complex organic matter, making brown algal biomass recalcitrant to microbial remineralization (Arnosti 2008; Deniaud-Bouët et al. 2017; Ricart et al. 2022; Sichert et al. 2026). Biomass allocation, such as sinking and drifting, offers a potent pathway to carbon sequestration in the ocean (Krause-Jensen and Duarte 2016; Li et al. 2022). Moreover, brown algae actively externalize large amounts of the matrix polysaccharide fucoidan, which has recently been identified as a putative carbon storage in the ocean (Hellige et al. 2026b).

Fucoidan is primarily composed of the deoxyhexose L-fucose and is exclusively produced by ochrophytes, like brown algae and diatoms, and some sea cucumbers (Pereira et al. 1999; Popper et al. 2011; Deniaud-Bouët et al. 2017; Huang et al. 2021). The high fucose content distinguishes fucoidan from other plant- and algae-derived polysaccharides (Popper et al. 2011). Secreted fucoidan serves as a degradation-resistant molecular adhesive that aggregates allochthonous organic matter into marine snow (Vidal-Melgosa et al. 2021; Hellige et al. 2026a). These sinking organic-rich aggregates sequester carbon and other elements via the biological carbon pump in the ocean interior (Boyd et al. 2019). Thus, accurate quantification of fucoidan is crucial for monitoring the recalcitrant carbon output of marine brown algae. This important baseline estimate would enable policy-making and carbon-credit assignment in reforestation strategies or aqua-farming.

Current state-of-the-art approaches to measure fucoidan usually involve sophisticated and costly technologies. Among the leading techniques are high-performance anion-exchange chromatography with pulsed amperometric detection (HPAEC-PAD), mass spectrometry (MS), and immunolabelling (Torode et al. 2015; Vidal-Melgosa et al. 2021; Salmeán et al. 2022; Buck-Wiese et al. 2023; Hellige et al. 2026b; Reyes-Weiss et al. 2026; Sichert et al. 2026). Despite their value, these techniques are expensive, require time-consuming sample preparation and measurements, and need dedicated personnel to operate. This resource requirement excludes research laboratories with limited financial resources and underscores a demand for more accessible and faster techniques to measure fucoidan.

Spectrophotometric assays offer a promising alternative to current methods for fucoidan measurements. Carbohydrate assays such as the 3-methyl-2-benzothiazolinonehydrazone assay (MBTH), 2,4,6-tripyridyl-s-triazine assay (TPTZ), or phenol-sulfuric acid assay (PSA) are well-established and have been extensively applied in marine carbohydrate measurements (DuBois et al. 1956; Burney and Sieburth 1977; Johnson and Sieburth 1977; Myklestad et al. 1997; Anthon and Barrett 2002; Hu et al. 2024). However, these assays are dedicated to measuring bulk carbohydrate concentrations and do not differentiate monosaccharides. A deoxyhexose-specific colorimetric assay has been reported previously (Dische and Shettles 1948, 1951; Gibbons 1955) and applied to brown algae fucoidan extracts (Kadam et al. 2015; Deniaud-Bouët et al. 2017; January et al. 2019; Wilkinson et al. 2024; Reyes-Weiss et al. 2026). The assay relies on sulfuric acid hydrolysis at high temperature and a subsequent reaction of free deoxyhexoses with thiols such as L-cysteine or thioglycolic acid in darkness. The resulting absorbance difference at 396 and 427 nm is proportional to the deoxyhexose concentration in the sample, i.e., L-fucose or L-rhamnose. However, the protocols differ considerably between studies, and the assay’s applicability to seawater remains uncertain.

Here, we verified, improved, and tested the usability of this deoxyhexose assay for the quantification of fucoidan in seawater. Our results confirm that the assay is robust against contaminants, including proteins, high salt concentrations, and alternative sugars common in seawater and after chromatographic extraction. We determined the assay’s sensitivity threshold, standardized the protocol, and reduced the measurement time to <1 hour. Finally, we could quantify fucoidan release from brown algae by combining a one-step anion exchange chromatography extraction with the deoxyhexose assay and our measurements are in good agreement with previously reported seawater fucoidan concentrations.

## 2 Methods

### 2.1 Chemicals and materials

Analytical-grade chemicals with ≥95% purity, and type 1 ultrapure water were used. For the reactions, the samples were heated in a thermo block (BioShake IQ, Quantifoil Instruments GmbH, Jena, Germany) and absorbances were measured in flat-bottom polystyrene 96-well plates (Sarstedt, Nürnberg, Germany) in a plate reader (SpectraMax id3, Molecular Devices, San Jose, California, United States of America) or spectrophotometer (D30 Bio Photometer, Eppendorf, Hamburg, Germany) for detailed spectra.

### 2.2 Assay performance

The assay was performed according to Dische and Shettles (1951). 100 µL sample was hydrolyzed with 450 µL sulfuric acid (6:1 acid: water) and heated to 99°C for 3 min. After heating, the samples were cooled rapidly on ice, and 10 µL of a 3% (w/v) L-cysteine HCl solution was added to the cold samples and mixed thoroughly. After 2 h of incubation in darkness, the optical density at 396 and 427 nm was measured. The absorbance delta at 396 and 427 nm (Δλ) was calculated and referenced to deoxyhexose standards, either L-fucose or L-rhamnose.

### 2.3 Determination of the limit of blank and the limit of detection

The accuracy parameters limit of blank (LoB), limit of detection (LoD) and limit of quantification (LoQ) were estimated according to equations 1-3 (Armbruster and Pry 2008).

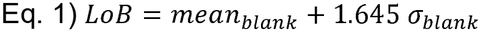

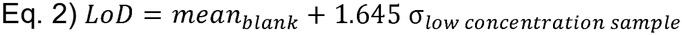

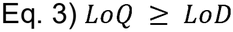

LoB and LoD were determined by measuring water blanks and low-concentration samples at 1 µg mL^-1^ L-fucose (n = 30, technical replicates) in water, respectively. Outliers were identified by boxplots and excluded from analysis (n_detected outliers_ = 1).

### 2.4 Measurement of fucoidan in seawater

For measuring dissolved fucoidan, seawater was taken from rocky shores populated with brown algae. We sampled three times 1 liter of seawater at two sites: Trondheim Biological Station, NTNU, Norway (63° 26’ 27.0″ N 10° 20’ 55.5″ E, sampled on 28. April 2026) and Helgoland Osthafen, Germany (54° 11’ 00.0″ N 7° 53’ 21.3″ E, sampled on 13. May 2026). The Trondheim site had stronger waves than at the Helgoland site, which was more protected in the harbor bay. The samples were transported uncooled to the laboratory in Bremen because of cold-chain problems during transit. Before analysis, samples were filtered onto 0.2 µm polyethersulfone (PES) filters and degassed using a vacuum at -200 mbar for >10 min. Fucoidan was extracted and concentrated from seawater via anion exchange chromatography (AEX) (Sichert et al. 2021). For this, the samples were buffered with 20 mM Tris-HCl pH 8.0 (final concentration) to ensure fully charged anion exchange resins. About 1000 mL of the sample was loaded at 1 mL min^-1^ on a HiTrap ANX high sub FF column (Cytiva) that was equilibrated prior with 5 mL of 20 mM Tris-HCl pH 8.0 using a peristaltic pump (Innofluid). Subsequently, the loaded column was attached to an Äkta Start system (Cytiva). Unbound compounds were removed by washing with 5 mL of 0.5 M NaCl in 20 mM Tris-HCl, pH 8.0, corresponding to the ionic strength of seawater. Fucoidan was eluted with 6-7 mL of 2.5 M NaCl in 20 mM Tris-HCl, pH 8.0, in 1 mL fractions. Columns were reconstituted via sequential washing with 5 mL each of 5 M NaCl in 20 mM Tris-HCl pH 8.0, 1 M NaOH, 5 M NaCl in 20 mM Tris-HCl pH 8.0, deionized water, and 20% (v/v) ethanol for storage. All samples were measured in technical replicates (n = 3). All used buffers were sterile-filtered on 0.2 µm PES filters and degassed under vacuum before application, as described above.

### 2.5 Statistical analysis

All statistical analyses were done using RStudio v4.3.2. Differences between treatments were tested via analysis of variance (ANOVA). Normality and homoscedasticity were tested before performing ANOVA with the Shapiro-Wilk and Bartlett tests, respectively. We set the significance level alpha to 5%. Spectral similarity of L-fucose and L-rhamnose was tested via a Pearson correlation test.

## 3 Results

### 3.1 Reagent ratios and reaction times determine reaction kinetics

We modified the assay protocol by adjusting the water-to-acid ratio in our samples in order to use pure 95% sulfuric acid instead of 6:1 diluted acid as originally proposed, yielding a sample-to-acid ratio of 1:2.35. This decreased the reaction volume and increased total signal intensities but sustained the same reactivity of the assay (supplementary Figure 1). We further evaluated the performance of the deoxyhexose assay by varying the duration of heating at 99°C, the subsequent incubation time, the concentration of sulfuric acid, the sample volume, and the L-cysteine concentration.

In all tested heating durations, Δλ reached a maximum after 90-120 min of incubation upon the addition of L-cysteine. Δλ stayed stable with only a minor gradual signal decrease over time (Figure 1). Maximum Δλ was reached in the samples heated ≤1 min after the addition of sulfuric acid. Prolonged heating resulted in a decrease in Δλ maxima. However, this short heating produced results with low reproducibility, as some replicates reacted only weakly (data not shown).

**Figure 1:**
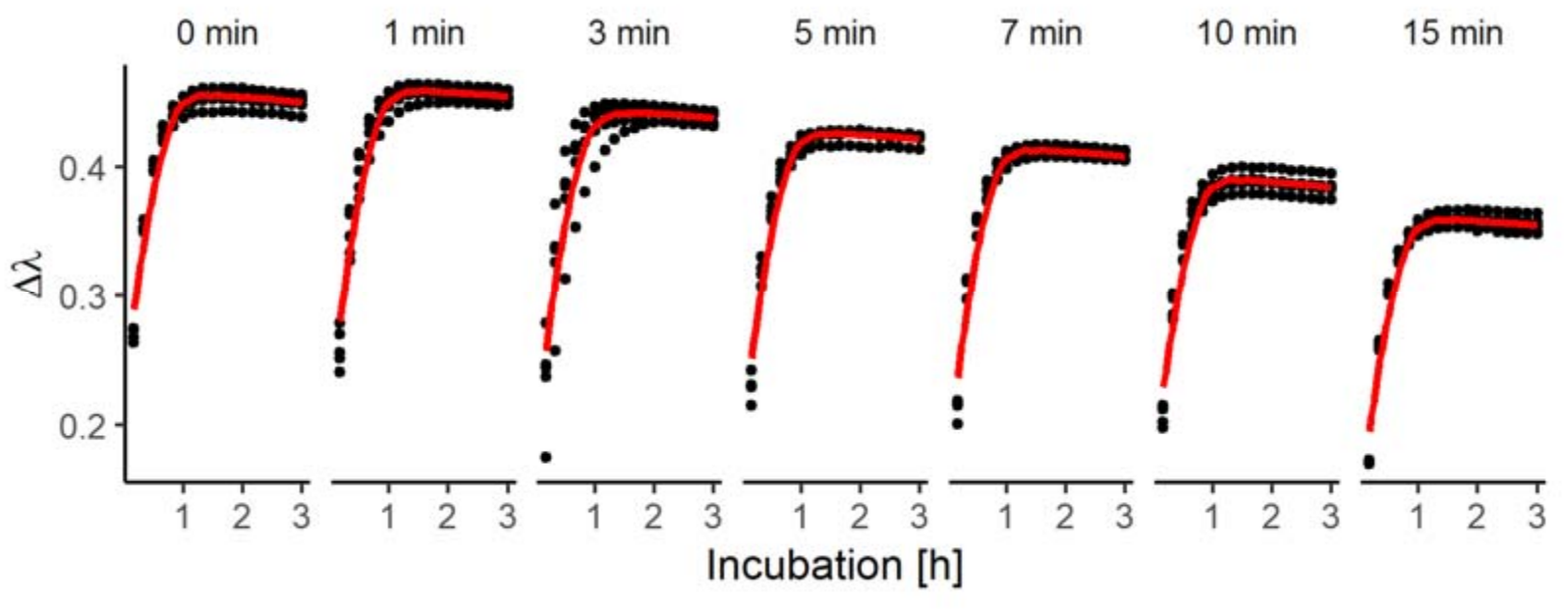
Short heating of acidified samples gives stronger signals that peak after 2 hours of incubation with L-cysteine. Signal development was measured over time at varying heating times. L-rhamnose (20 µg mL^−1^) was heated in sulfuric acid for 0, 1, 3, 5, 10, and 15 min. Δλ was measured every 10 min for 3 h. Each measurement was performed in technical replicates (black dots, n = 5) and averaged for comparison (red line).

In contrast, heating for 3-10 min gave more reproducible readouts with low variability between technical replicates (S.D. = <2% of the measured mean absorbance). We further assessed the effect of varying sample-to-acid ratios. The maximum absorbance was reached when 235 µL 95% sulfuric acid was used (Figure 2 A).

**Figure 2:**
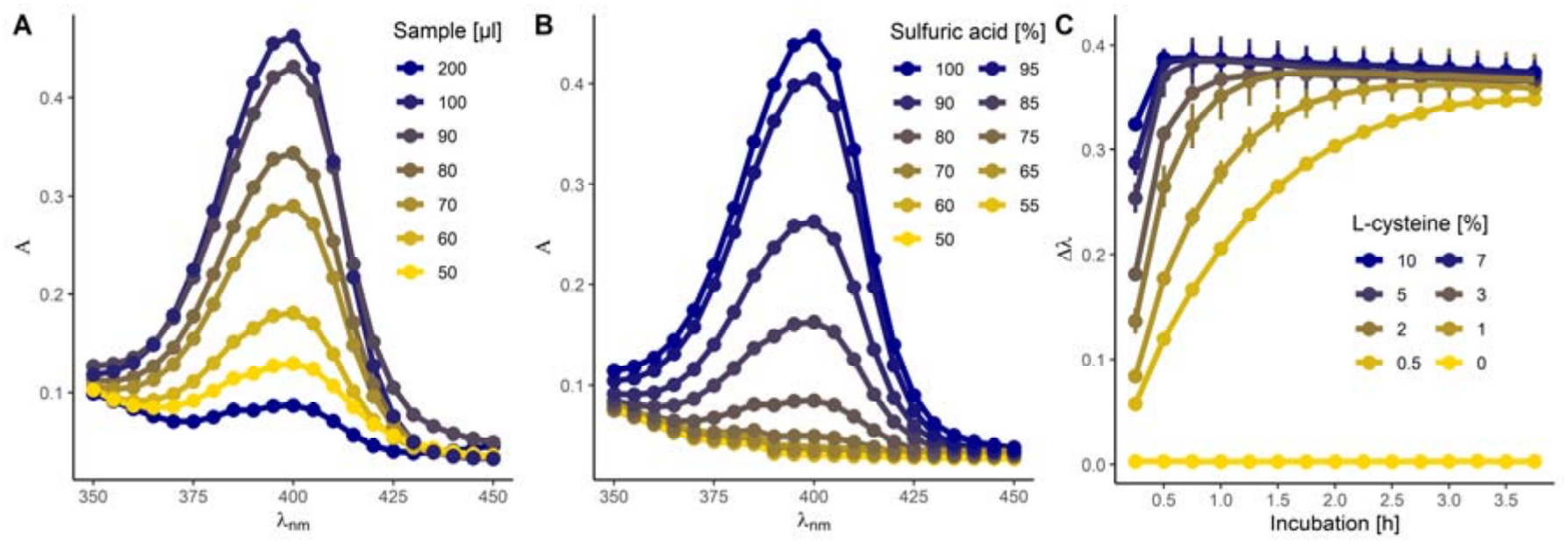
A ratio of sample to 95% sulfuric acid of 1:2.35 gives the strongest reaction signal (A, B), while reaction kinetics are governed by L-cysteine concentrations (C). Absorbance spectra of 20 µg mL^-1^ aqueous L-fucose solution were measured with varying acid-to-water ratios. The L-cysteine assay was performed with varying sample volumes (A) and dilutions of pure >95% sulfuric acid (B). 100% in (B) corresponds to 100 µL sample. Absorbance spectra were measured with 5 nm resolution in the plate reader. (C) Higher L-cysteine concentrations increase reaction kinetics. The reaction of 20 µg mL^-1^ L-rhamnose was measured over time with varying concentrations of L-cysteine % (w/v). The absorbance of Δλ was measured in technical replicates (n = 3) in a plate reader.

We observed a similar result when varying the sample volume and found maximum signal intensity for a sample volume of 100 µL (Figure 2 B). Thus, maximum Δλ was obtained when heating the sample for 3 min and incubating for 120 min with a sample-to-acid ratio of 1:2.35. We further investigated the effect of different L-cysteine concentrations on the reaction. We found that changing the L-cysteine concentration does not affect the signal intensity but increases the reaction kinetics. Thus, samples with ≥5% (w/v) L-cysteine reduced the incubation time for maximum signal intensity from 120 min to 30 min (Figure 2 C).

### 3.2 High sensitivity and linearity for deoxyhexose measurements

We investigated the assay’s limit of blank (LoB), limit of detection (LoD), and limit of quantification (LoQ). We determined LoB at Δλ = 0.00628 and LoD at Δλ = 0.00714. We exemplified the LoD by measuring dilute L-fucose standards (technical replicates n = 3; Figure 3 A) and could quantify L-fucose <1 µg mL^-1^. Based on the obtained calibration curve from Figure 3 A, the assigned LoD corresponds to 0.21 µg mL^-1^.

**Figure 3:**
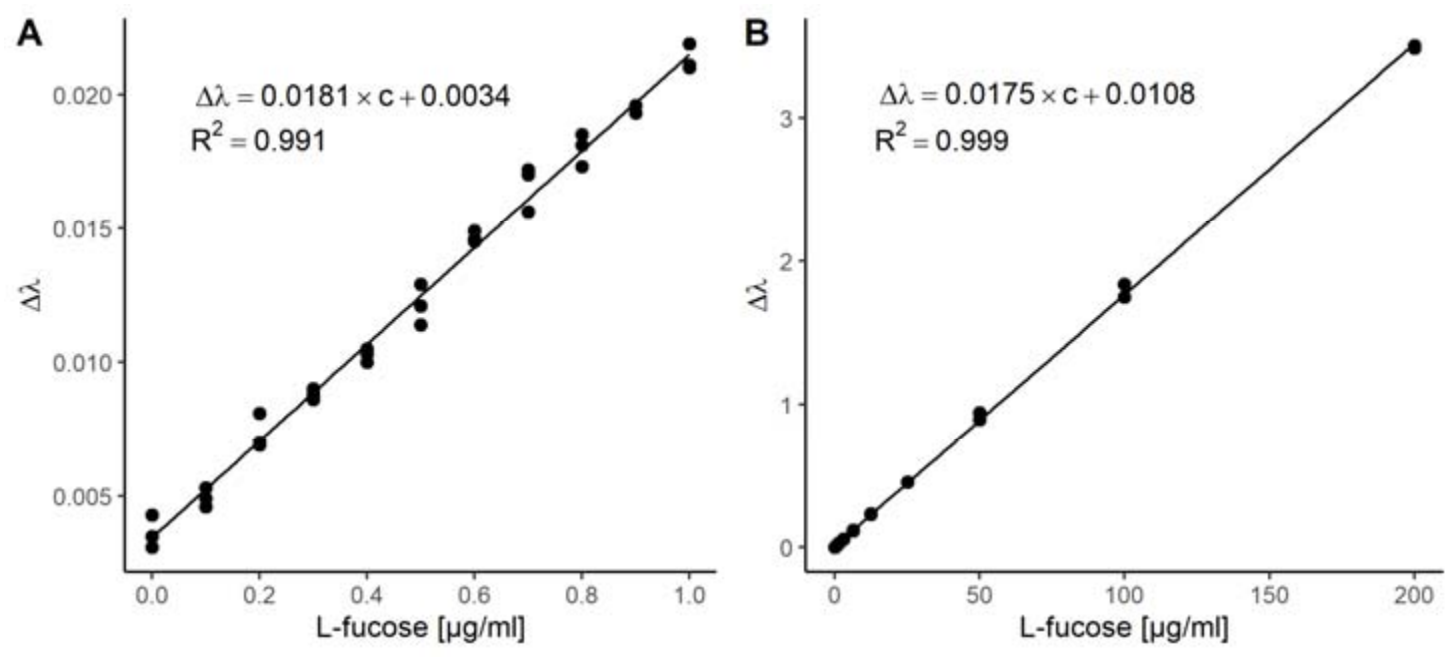
L-cysteine assay shows a wide linear dynamic range across the measurable concentration spectrum. The linearity of two sets of (A) low and (B) high L-fucose concentrations was compared in technical replicates (n = 3).

Given the good linearity, we approximate LoD ≈ LoQ. We explored the extent of the linear dynamic range and measured L-fucose with increasing concentrations up to 200 µg mL^−1^ (Figure 3 B). This corresponded to the saturation limit of the employed photometer. The linear regressions of the low and high concentration ranges gave comparable results with good fits, indicating a pronounced linearity of the assay across the measurable concentration spectrum.

### 3.3 Good interchangeability between deoxyhexoses

We examined the assay’s performance when directly comparing the absorbance spectra of the most common deoxyhexoses, L-fucose and L-rhamnose (supplementary Figure 2). At equal concentration, L-fucose absorbed slightly less around 400 nm than L-rhamnose (supplementary Figure 2 A). However, normalized spectra of L-fucose and L-rhamnose agreed well, indicating the same reaction product but different reactivity of the educts (Pearson P > 0.999, t = 407.67, df = 99, supplementary Figures 2 and 3). These absorbance differences agreed with the deoxyhexoses’ standard curves, where L-rhamnose showed a ∼15% steeper regression fit than L-fucose (supplementary Figure 2).

### 3.4 Low interference of monosaccharides, proteins and salt

Non-deoxyhexoses were previously reported not to interfere with the assay (Dische and Shettles 1948, 1951; Gibbons 1955). To further substantiate this, we analyzed detailed absorbance spectra of different monosaccharides in the assay (Supplementary Figure 4 A). The monosaccharides D-arabinose, D-galactosamine, D-galacturonic acid, D-glucuronic acid, D-mannitol, and D-xylose did not absorb in the measured spectrum. In contrast, 1,6-anhydro-D-glucose, D-fructose, D-galactose, D-glucose, D-mannose, and Methyl-D-mannose showed symmetric absorbance maxima at around 410 nm. The deoxyhexoses L-fucose and L-rhamnose showed a unique asymmetric absorbance that peaked at 395 nm and decreased steeply toward 430 nm (Supplementary Figures 2 and 4). Thus, subtracting the absorbances at 400 nm and 430 nm yields values >0 for deoxyhexoses and ∼0 for other monosaccharides. This makes the assay specific for deoxyhexoses. Notably, the reaction of the deoxyhexose assay produced distinct colors for individual monosaccharides (supplementary Table 2).

**Figure 4:**
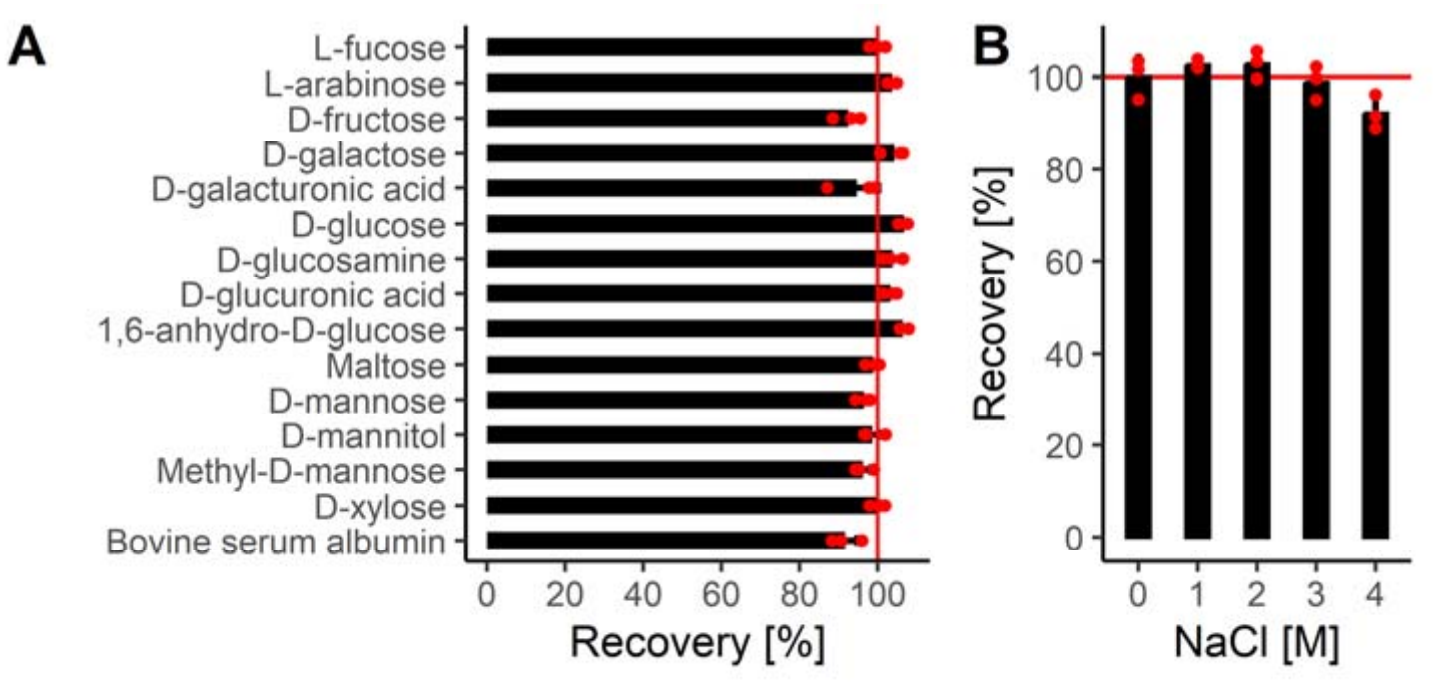
The L-fucose signal is independent of the presence of alternative sugars, protein, and salt. L-fucose (20 µg mL^−1^) was measured in samples with excess of various alternative sugars, protein (BSA), and DNA (200 µg mL^−1^) (A), or salt (B). The red line corresponds to the relative recovery of a pure L-fucose sample. Error bars represent the S.D. of technical replicates (n = 3).

We examined the assay’s robustness against contamination, i.e., non-deoxyhexose impurities, further and determined the recovery of deoxyhexoses in the presence of excess non-deoxyhexoses, protein, or salt (Figure 4). We found good recovery in all tested conditions. Bovine serum albumin and D-fructose had the greatest effect on the deoxyhexose recovery, with deviations of 8.3% and 7.5%, respectively (Figure 4 A). High salt concentrations did not significantly affect the deoxyhexose recovery, except for the highest tested concentration, where recovery values dropped by 7.8% (ANOVA; F_1,13_ = 6.461, Figure 4 B). Given the weak but clear interference of other hexoses on the assay, LoB and LoD were determined in L-fucose samples with excess D-glucose (Supplementary Table 1). For the LoB, a solution with 200 µg mL^-1^ D-glucose in water was used. For the LoD, the D-glucose solution was supplemented with 1 µg mL^-1^ L-fucose. LoB and LoD were significantly lower than the values measured in water.

Overall, Δλ of D-glucose blanks were near 0 or just <0 and showed greater standard deviations than pure water blanks (supplementary Table 1), leading to negative values for LoB and LoD and therefore a slight underestimation of deoxyhexose concentrations in a mixed sample. In summary, the assay measures deoxyhexoses reliably in the presence of the most common contaminants in seawater.

### 3.5 Readout is highly sensitive to wavelength choice

We assessed the optimal readout wavelengths for the assay. For this, we measured detailed absorbance spectra with 1 nm resolution of D-glucose, D-galactose, D-mannose, L-fucose, and L-rhamnose. D-glucose, D-galactose, and D-mannose peaked at 412 nm (supplementary Figure 5). In contrast, the maximum absorbance for L-fucose and L-rhamnose lies at 399 nm. The maximum value for the absorbance delta around the hexose peak (412 nm) was determined at Δmax = 395 nm - 429 nm. This contrasts with the originally chosen wavelengths at 396 nm and 427 nm. However, despite reaching maximum values for deoxyhexoses (+1.3% improvement), the absorbance delta for alternative sugars increased too (+>500%). We therefore consider the original absorbance delta at 396 nm and 427 nm as optimal.

### 3.6 Anion exchange chromatography extracts dissolved seawater fucoidan

We tested the deoxyhexose assay in seawater samples to measure dissolved deoxyhexose-containing anionic polysaccharides. After extracting anionic macromolecules from seawater via anion-exchange chromatography, we measured deoxyhexose concentrations in each elution fraction. At both sites, we detected anionic deoxyhexose-containing polysaccharides at levels above the LoD in the chromatography fractions. With ∼6.8 µg L^-1^, Helgoland seawater was richer in anionic deoxyhexoses than the Trondheim fjord seawater with 1.3 µg L^-1^ (Figure 5). This corresponds to 2.98 µg C L^-1^ and 0.57 µg C L^-1^, respectively, assuming a C% in deoxyhexose of 43.9%.

**Figure 5:**
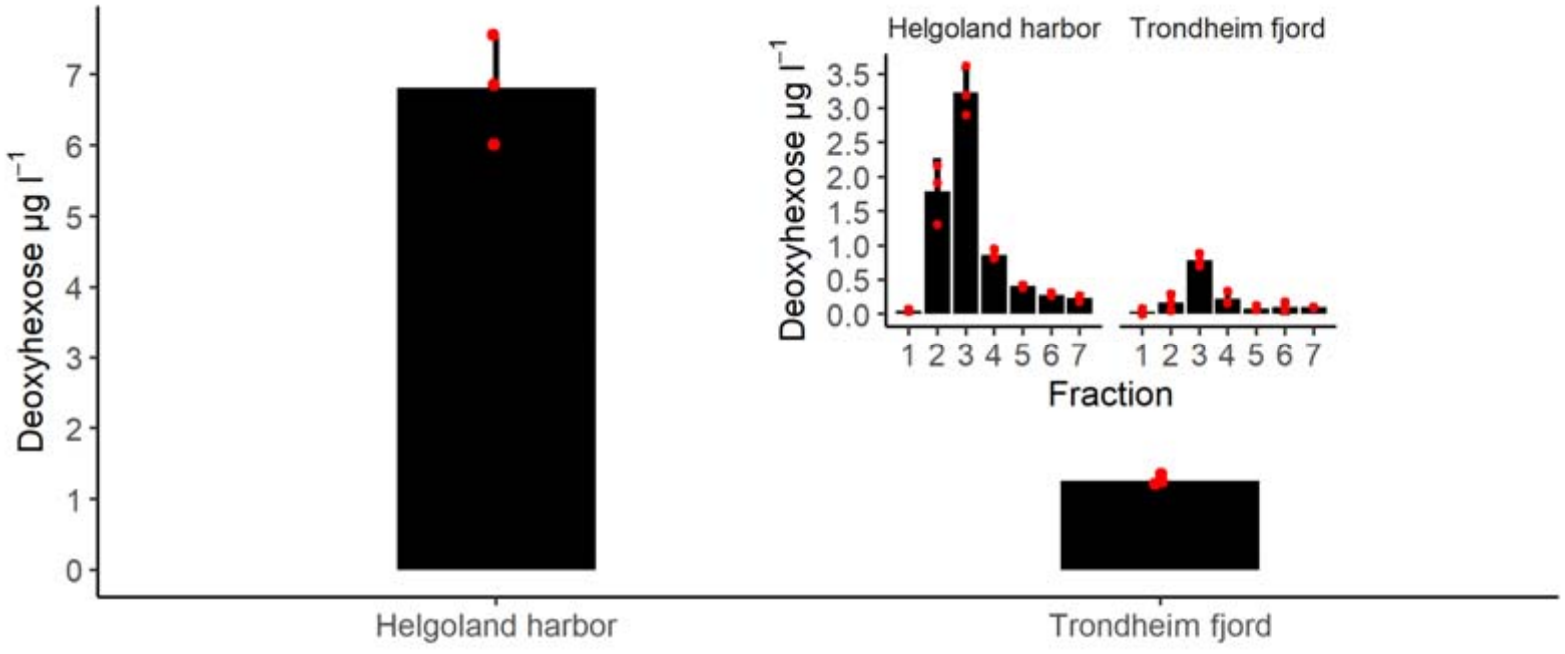
Anionic deoxyhexose-rich polysaccharides were recovered from seawater after anion exchange chromatography. Filtered seawater was loaded onto anion exchange columns, and anionic macromolecules were eluted from the column isocratically in a fractionated manner. The depicted data show the cumulative and fraction-resolved (inset) quantities of deoxyhexoses per liter of seawater at the two sampling sites measured in technical replicates (n = 3).

Notably, by using anion exchange chromatography for concentrating anionic seawater polysaccharides and fractionated isocratic elution, we could raise deoxyhexose concentrations above the assay’s LoD (Figure 5 inset).

## 5 Discussion

Here, we evaluated the performance of the deoxyhexose assay proposed by Dische and Shettles (1948) and extended its application to measure environmental fucoidan using ion exchange chromatography.

We assessed the assay’s sensitivity to protocol deviations and robustness to contaminants, and determined its limit of detection. Originally, the authors proposed reagent ratios of L-cysteine solution to aqueous sample to 6:1 diluted sulfuric acid of 1:10:45, but provided no supporting data. Here, we provide this data and show that the ratio can be reduced to 1:10:23.5 when using 95% sulfuric acid. Further, we demonstrate that deviations from this ratio significantly affect readout quality. Dische and Shettles tested the difference between 3% and 10% L-cysteine reagents but found little effect (Dische and Shettles 1948). Our findings support this but also reveal that different L-cysteine concentrations affect the reaction kinetics within the first hours of the reaction. Prolonged incubation, in turn, realigns signal intensities across samples with different L-cysteine concentrations. We further find that high L-cysteine concentrations reduce the incubation time for maximal signal readout. Concentrations ≥5% L-cysteine, however, saturated the reaction. This points toward first-order reaction kinetics at low L-cysteine concentrations and saturation at higher concentrations.

Moreover, we show that the heating and incubation time affect signal intensity and reproducibility of the assay. Short heating decreases the assay’s reproducibility, while longer heating weakens the signal. This may indicate an incomplete reaction and analyte degradation (Pilath et al. 2010). A decay of analyte recovery upon heating has been reported previously (Tortorella et al. 1988). However, we could not reproduce this to the same extent and found only small effects of heating time on analyte recovery. Originally, the incubation time of the acidified sample in L-cysteine was specified as 3-4 hours until readout but without supporting data for this selection (Aminoff and Morgan 1951; Dische and Shettles 1951). Gibbons (1955) adapted this incubation time and tested the assay’s performance when comparing L-cysteine with an alternative reagent, thioglycolic acid (TGA). Within the first 6 hours of incubation, Gibbons found a stable signal in samples with TGA and a steady increase in L-cysteine samples. While we did not investigate the reactivity of TGA, our results show a stable signal for L-cysteine throughout the first 3 hours of incubation, contrasting Gibbons’ work. These discrepancies might be due to differences in the measured wavelengths. Gibbons measured the absorbance delta at 400 nm and 430 nm, while we measured 396 nm and 427 nm. We show that such deviations can have substantial effects on measurement accuracy. Based on our findings, we propose an updated assay procedure for accurate deoxyhexose quantification: 100 µL of aqueous sample is heated for 3 min with 235 µL of 95% sulfuric acid, cooled rapidly on ice, and incubated with 10 µL of ≥5% L-cysteine solution in darkness for >30 - 60 min, and the absorbance at 396 and 427 nm is measured and referenced to deoxyhexose standards.

We further demonstrate that the assay is highly sensitive and robust to typical seawater contaminants. Deoxyhexoses can be measured reliably at concentrations as low as 0.21 µg mL^-1^, making the assay comparable to other chemical carbohydrate assays like the phenol-sulfuric acid assay, 3-methyl-2-benzothiazolinonehydrazone (MBTH) assay, or the 2,4,6-tripyridyl-s-triazine (TPTZ) assay (Johnson and Sieburth 1977; Myklestad et al. 1997; Anthon and Barrett 2002; Kurzyna-Szklarek et al. 2022; Hu et al. 2024). However, the sensitivity of the deoxyhexose assay also depends on sample purity. In highly impure samples, measurements may be slightly inaccurate. To address this, Dische and Shettles suggested incorporating L-cysteine-free controls (Dische and Shettles 1951). We did not include this measure because interference from other hexoses was small, and such controls would double the number of samples without significant improvement in readout. Lastly, we found a vast linear dynamic range across the entire measurable spectrum, spanning deoxyhexose concentrations from 0.2 to ∼200.0 µg ml^−1^. Such an extended range is rare for chemical assays that tend to become non-linear at extreme concentrations (Gold et al. 2025). In summary, we show that the deoxyhexose assay measures reliably and sensitively in complex samples.

We applied the deoxyhexose assay in combination with AEX to measure fucoidan in brown algal seawater (Sichert et al. 2021). This approach selected and concentrated anionic macromolecules and enabled measurements of ambient fucoidan concentrations below the LoD, which are typical in seawater (Buck-Wiese et al. 2023). Subsequent screening of AEX samples with the deoxyhexose assay revealed detectable fucoidan concentrations at both sampling sites in the Trondheim fjord and Helgoland harbor. However, we cannot fully exclude the possibility of false-positive fucoidan measurements in our extracts. These false-positives could stem from other deoxyhexose-containing polysaccharides, such as green algal sulfated rhamnan or ulvan (Lee et al. 1998; Tako et al. 2017; Arnosti et al. 2021). Thus, ecological information about dominant algal species at the sampling site is important. In our case, green algae were absent, making false-positive fucoidan detection unlikely.

Notably, our measurements may underestimate the true fucoidan carbon content. Fucoidans also contain other monosaccharides besides L-fucose that are not detected with our method. Despite these uncertainties, our results agree with studies that measure fucoidan with state-of-the-art techniques, like HPAEC-PAD and LC-MS, which report 20-90 µg fucoidan L^-1^ in brown algal seawater, in contrast to the 6.8 µg L^-1^ measured here (Hellige et al. 2026b). This discrepancy may be explained by differences in the sampling sites, time points, temperatures, or sampled brown algae species, which can all affect the secretion and concentration of fucoidan (Skriptsova 2016; Fletcher et al. 2017; Ponce and Stortz 2020; Sichert et al. 2021; Hellige et al. 2026b).

In summary, we show that fucoidan can be extracted from filtered seawater in a single chromatographic step (Sichert et al. 2021) and measured rapidly with high accuracy and sensitivity with the deoxyhexose assay. We further wish to highlight the simplicity of the fucoidan extraction workflow that, in essence, requires a filtration unit, a peristaltic pump, small, reusable anion exchange chromatography columns, basic chemicals, and a photometer. This workflow offers a broadly applicable alternative to cost-intensive, sophisticated techniques such as HPAEC-PAD or LC-MS.

## 6 Conclusion

Fucoidans are increasingly recognized as carbon storage in the ocean (Vidal-Melgosa et al. 2021; Bligh et al. 2022; Salmeán et al. 2022; Buck-Wiese et al. 2023; Hellige et al. 2026b; Xu et al. 2026). Here, we demonstrate a fast and cost-effective protocol to measure dissolved fucoidan from seawater. Combining anion exchange chromatography with the deoxyhexose assay provides initial quantitative estimates of fucoidan and bound carbon equivalents with comparable quality to current state-of-the-art techniques but with more accessible equipment. In perspective, extended application of this workflow would allow the measurement of fucoidan output of brown algal ecosystems and aquafarms without the necessity of maintaining cost-intensive research infrastructure and highly trained personnel. Instead, people with non-scientific backgrounds could become more involved in measuring fucoidan, such as aquafarmers. This would greatly enhance the monitoring of brown algae blue carbon production. Such a monitoring effort, however, would require standardized international protocols and data management to ensure the quality and reliability of fucoidan measurements, together with ground-truthing samples measured with traditional methods. Lastly, the recalcitrance of fucoidan remains to be substantiated. Secondary pathways influencing fucoidan concentrations, such as the extent of microbial degradation and fucoidan aggregation, require further studies and a deeper understanding of the fate of carbon in the ocean.

## Supporting information

Supplementary_raw_data

## Acknowledgement

We thank Luiza Neves from SINTEF Ocean for kindly providing the seawater samples from Trondheim in Norway. We also thank Mikkel Schultz-Johansen for valuable discussions during the early stages of this project. We express gratitude to the International Max-Planck Research School (IMPRS) for Marine Microbiology of the Max-Planck Institute for Marine Microbiology and the University of Bremen for providing funding and support.

