## Supplementary_figures for "Deoxyhexose assay measures fucoidan for macroalgae carbon evaluation"

**Supplementary Material**

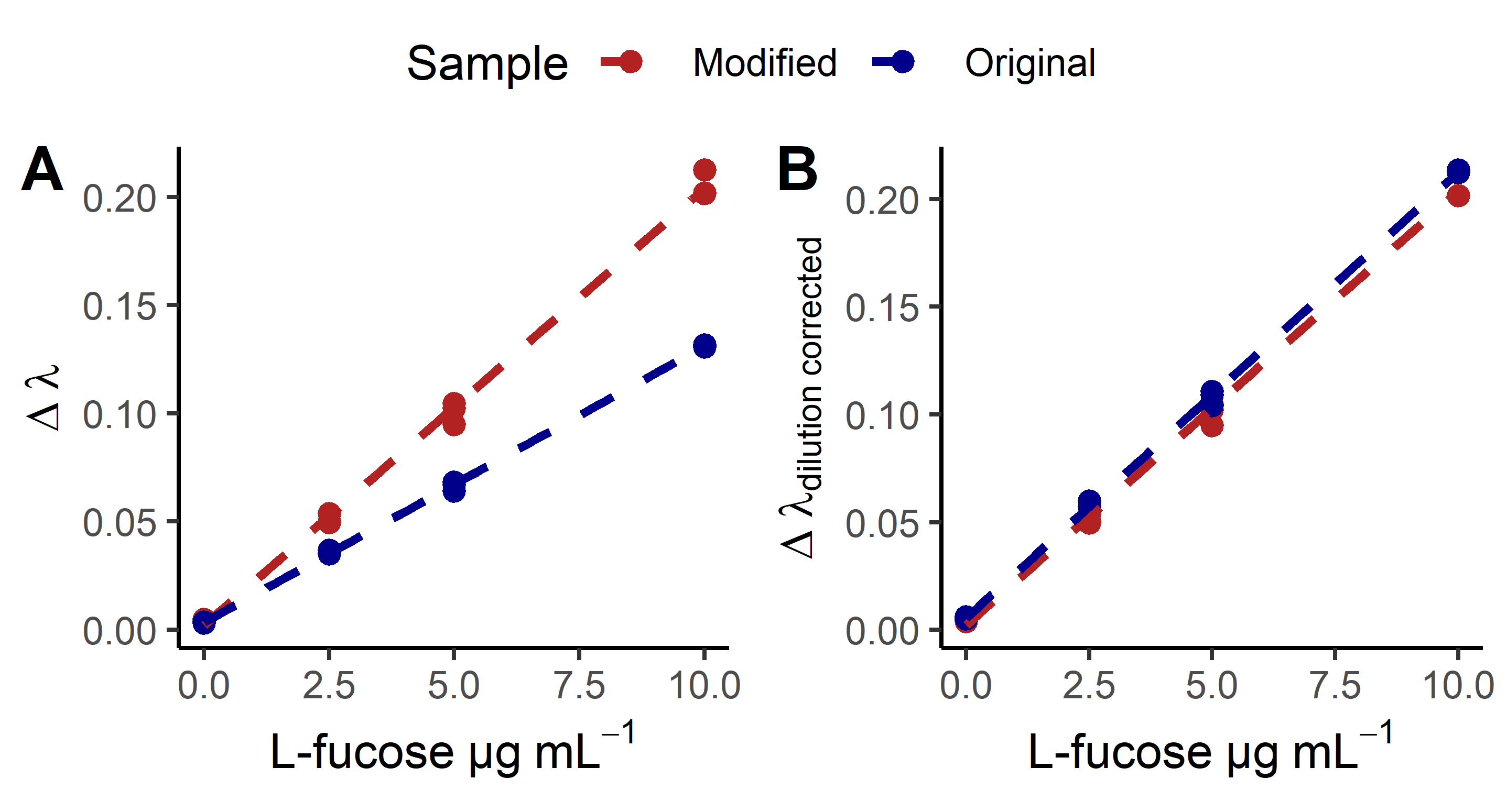

**Supplementary Figure 1:** Using 235 µL 95% sulfuric acid (modified) yielded higher signal intensities instead of using 450 µL of 6:1 diluted sulfuric acid (original). Measurements of L-fucose (A) gave the same results irrespective of the acid concentration used (B) when the measurements were corrected for volume differences in the two treatments. Reactions were done with 10% (w/v) L-cysteine and incubated for 45 min in darkness before measurement.

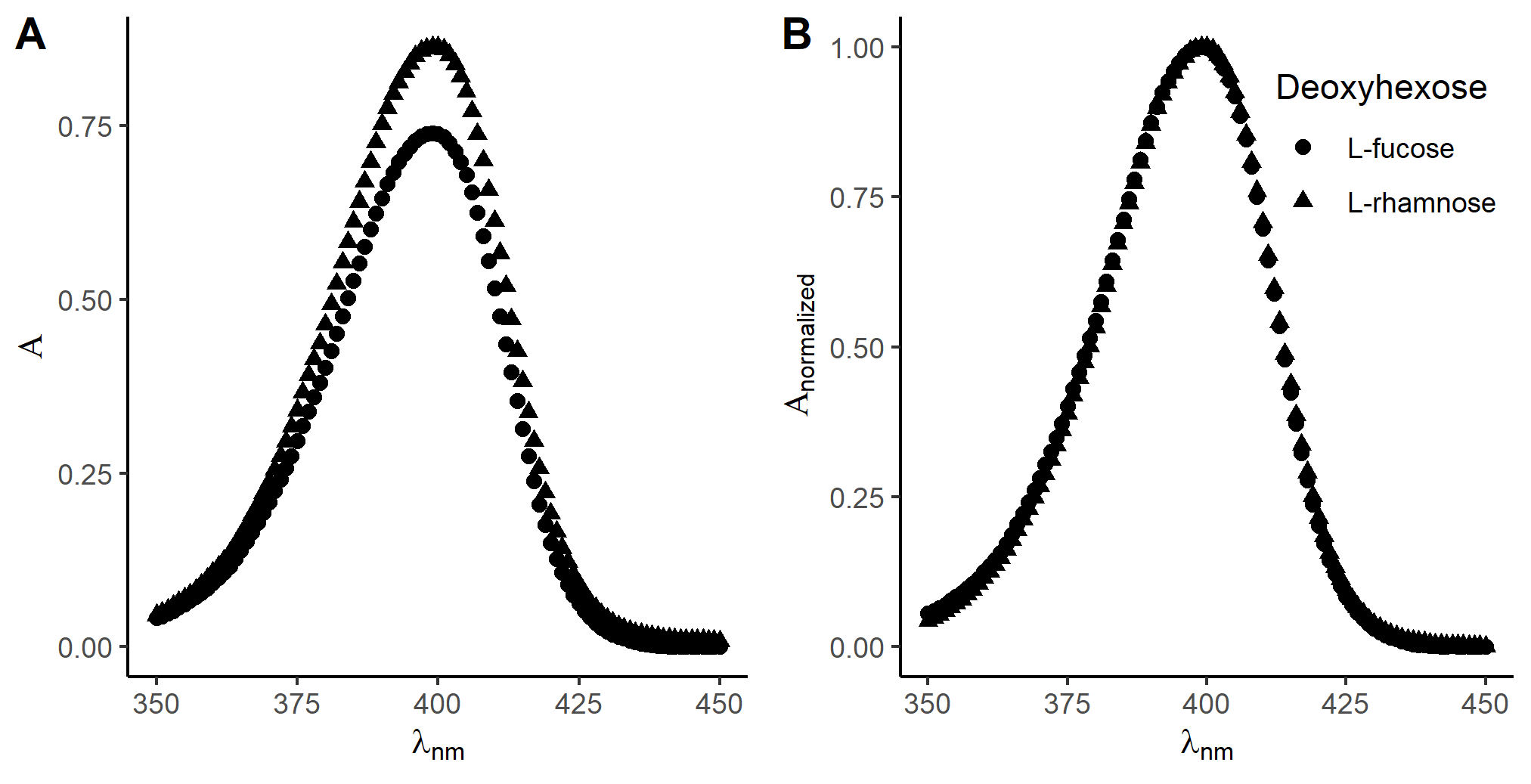

**Supplementary Figure 2:** L-rhamnose and L-fucose absorb differently despite identical spectra. Absorbance spectra of 100 µg/ml L-rhamnose and L-fucose were measured with 1 nm resolution on an Eppendorf BioSpectrophotometer (A). The absorbance spectra were normalized for comparison (B).

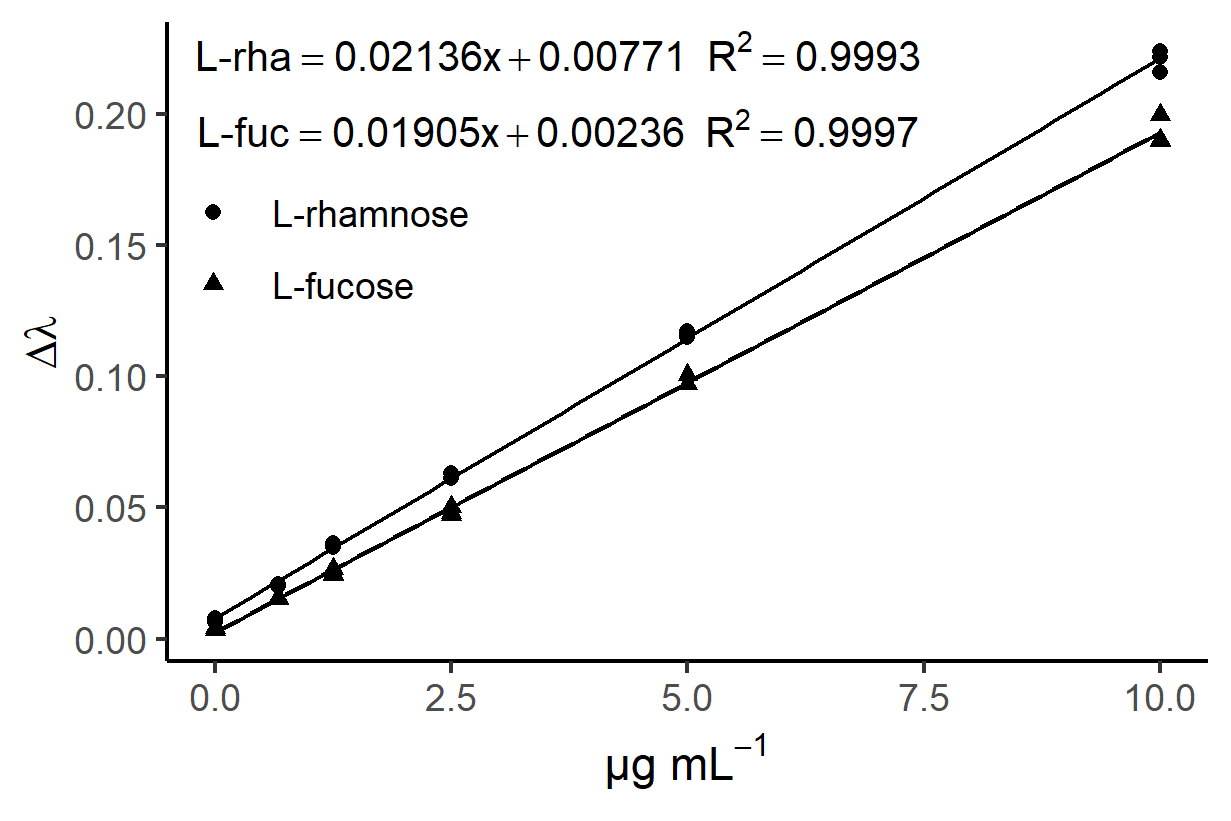

**Supplementary Figure 3:** L-fucose and L-rhamnose give precise standard curves with different slopes. L-fucose and L-rhamnose standards were measured in technical replicates (n = 3), and linear regressions were calculated based on replicate mean values of ∆λ.

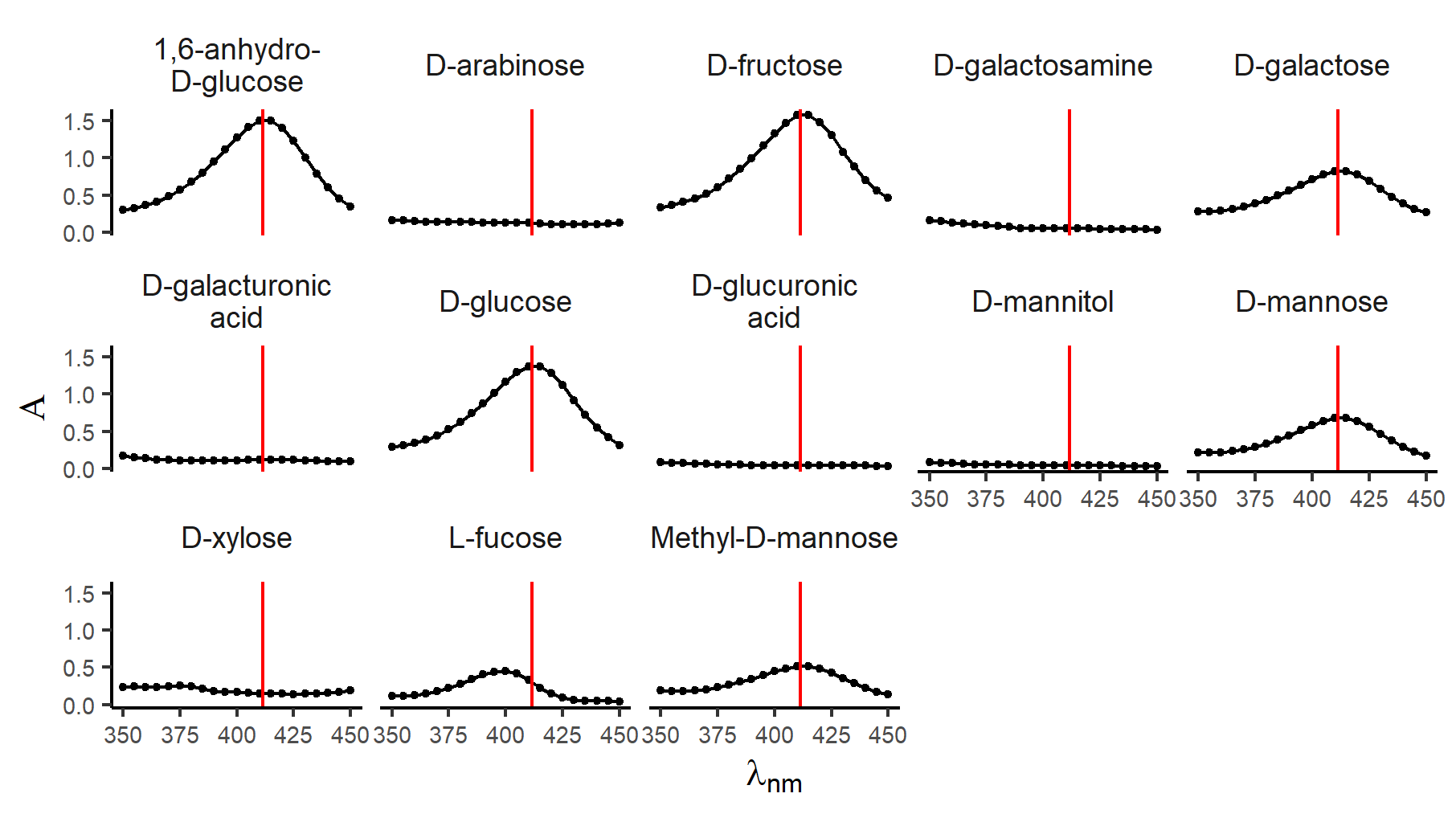

**Supplementary Figure 4:** Reactivity and absorbance spectra of different monosaccharides vary strongly. Absorbance spectra of different monosaccharides were measured at 200 µg mL^−1^. L-fucose was measured at 20 µg mL^−1^ to avoid oversaturation of the detector. The red line indicates the symmetry axis of the D-glucose peak.

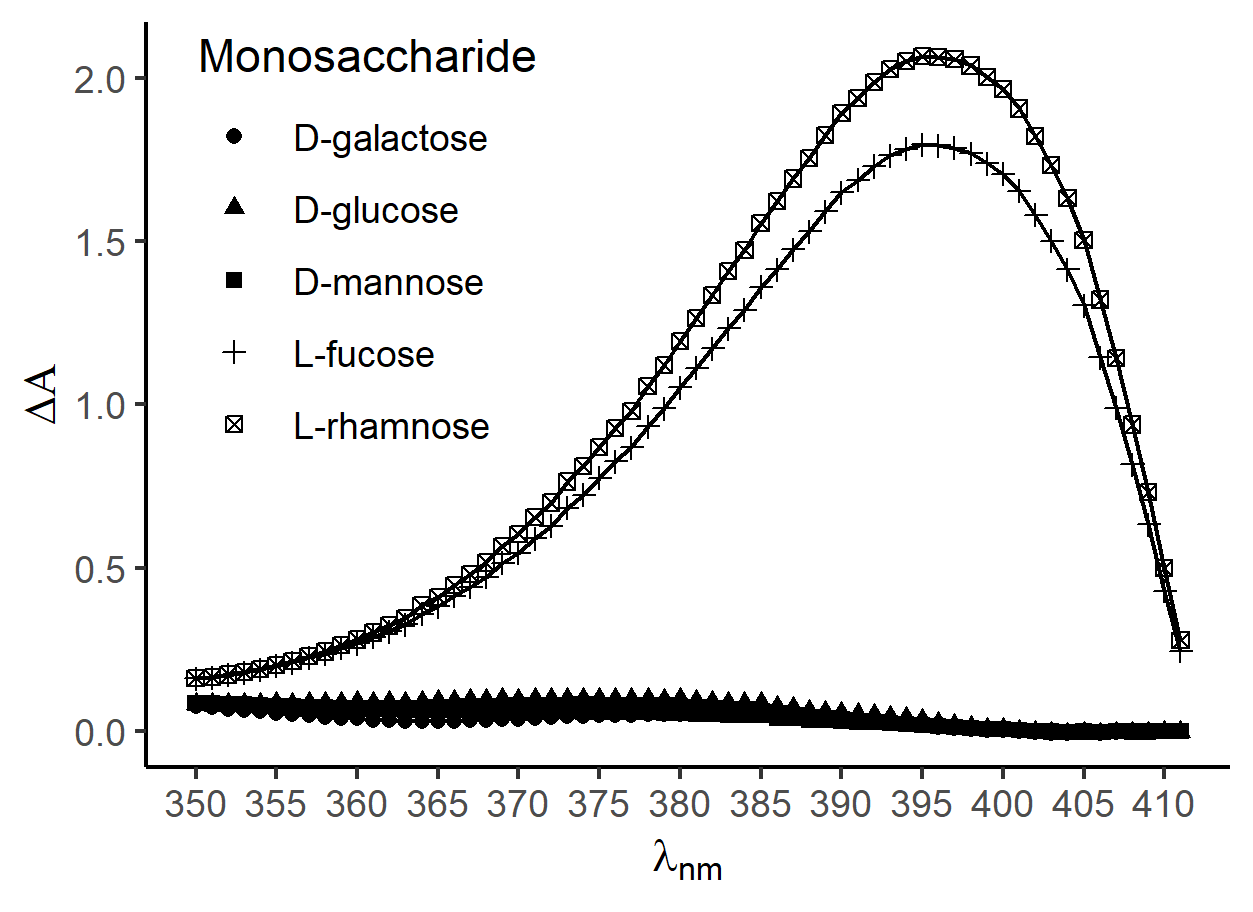

**Supplementary Figure 5:** Absorbance delta around the hexose absorbance peak is maximal at 395 nm. Absorbance spectra of the monosaccharides were measured in an Eppendorf BioSpectrophotometer at 100 µg/ml. The hexose absorbance peak was at 412 nm. The figure must be interpreted as “350 nm” corresponding to the delta of absorbance (∆A) at (412-62) nm – (412 + 62) nm.

**Supplementary Table 1:** LoB and LoD determination depends on the sample purity. L-fucose (1 µg mL^-1^) was used for the determination of LoB and LoD in pure water samples and in samples with excess glucose (200 µg mL^-1^) to assess the effect of contamination on the sensitivity of the deoxyhexose assay. LoB and LoD were determined according to Armbruster and Pry (2008) (n = 29; exclusive outliers n_outliers_ = 1).

| Parameter | Solution | mean (∆λ) | S.D. (∆λ) | L-fucose [µg mL^-1^]* |
| --- | --- | --- | --- | --- |
| LoB | Water | 0.00628 | 0.00054 | 0.159 |
| LoB | Glucose | 0.00017 | 0.00444 | -0.178 |
| LoD | Water | 0.00714 | 0.00052 | 0.207 |
| LoD | Glucose | 0.00396 | 0.00230 | 0.031 |

*L-fucose concentration was estimated based on the L-fucose standard curve from Figure 3 A L-fucose standard curve.

**Supplementary Table 2:** Colors of various monosaccharides (200 µg mL^-1^) when reacted in the deoxyhexose assay after 120 min and 72 h. Samples were mixed with L-fucose (20 µg mL^-1^).

| Monosaccharide | Color after 120 min incubation with L-cysteine | Color after 72 h incubation with L-cysteine |
| --- | --- | --- |
| 1.6-anhydro-D-glucose | Dark yellow | Dark blue |
| D-fructose | Orange | Brown-yellow |
| D-galactose | Green-yellow | Dark blue |
| D-galacturonic acid | Faint orange | Faint brown |
| D-glucosamine | - | - |
| D-glucose | Yellow | Green-blue |
| D-glucuronic acid | - | - |
| D-mannitol | - | - |
| D-mannose | Yellow | Green-yellow |
| D-xylose | Dark pink | Dark pink |
| L-arabinose | Pink | Faint pink |
| L-fucose (20 µg mL^-1^) | - | - |
| Methyl-D-mannose | Yellow | Dark green-yellow |
| Maltose | Dark yellow | Dark blue |
| L-fucose (200 µg mL^-1^) | Faint yellow | yellow |
